# A Curvature-Based Critical Framework for Microbial Lag Time and Secondary Growth Models

**DOI:** 10.64898/2026.11.29.769944

**Authors:** J.L. López-Carmona, J. Tronchoni León, S. Ventura Soto, E. Carrasco Jiménez

## Abstract

Microbial lag time is commonly described through empirical or physiological-state relationships, whereas its dependence on the geometry of secondary growth models remains largely unexplored. Starting from a non-autonomous microbial growth model with an environment-dependent resource exchange rate ***k*(*θ*)** and growth rate ***µ*(*θ*)**, we introduce the dimensionless celerity coefficient **Λ = Λ**_**0**_***k/µ*** and the relative-curvature quantities **Λ**_***µ***_ **= *µ***′′***/µ*** and **Λ**_***k***_ **= *k***′′***/k***. Their difference, ***H* = Λ**_***µ***_ **− Λ**_***k***_, defines a critical-curvature imbalance from which an inertial contribution to lag time is proposed as ***t***_***I***_ **= Ψ*H***_**+**_, yielding ***t***_***λ***_ **= *t***_***δ***_ **+ *t***_***I***_ (***t***_***δ***_ basal adaptation time).

Analytical results establish conditions governing critical transitions, curvature-index bounds, and the asymptotic behaviour of classical secondary models. In particular, quadratic cardinal zeros generate ***I*(Λ**_***µ***_) tends to **3*/*2**, whereas simple zeros lead generically to ***I*(Λ**_***µ***_) tends to **2**. These properties were examined for Bělehrádek, Ratkowsky, Arrhenius, and cardinal temperature models and were further assessed by numerical simulation.

Two complementary validation analyses were performed. Using the Zwietering dataset (Zwietering et al. 1994), the CTM-based curvature formulation with **Λ**_***k***_ **= 0** provided the best parsimonious lag-time fit (RMSE **= 0.369, *R***^**2**^ **= 0.921**), slightly outperforming the Adair–Zwietering formulation. Introducing a power-law **Λ**_***k***_ substantially improved the R3 formulation, reducing RMSE from **0.490** to **0.396**, whereas its effect on CTM was negligible and the R2 formulation remained comparatively poor. Using the anomalous suboptimal response of *Listeria monocytogenes* CIP 7831 (Bajard et al. 1996), the aCTMI identified a transition at ***T***_***c***_ **= 18.302°C**. Conventional smooth secondary models did not reproduce this transition directly through ***H* = 0**, but inverse curvature analysis yielded compatible resource exponents of ***n* = 1.991, 1.948**, and **1.994** for R3, CTM, and R2, respectively, close to the canonical quadratic case ***n* = 2**. Moreover, a global cubic ***C***^**2**^ representation constrained by ***n* = 2** and ***H*(*T***_***c***_**) = 0** retained a high-quality description of the growth response (RMSE **= 0.033, *R***^**2**^ **= 0.991**) and exhibited ***H* > 0** below ***T***_***c***_ and ***H <* 0** above it.

These results support relative curvature as a compact geometric descriptor linking environmental adaptation, lag-time variation, and thermal-regime transitions, while showing that the location of the critical state depends on the joint geometry of the growth and resource-exchange functions.

## 1 Introduction

The microbial lag phase represents a physiological transition during which cells adapt to a new environment before resuming active division (McMeekin et al. 2002). The total lag time, *t*_*λ*_, can be conceptually separated into two components. The first is an intrinsic or basal time associated with fundamental cellular processes required before proliferation, including DNA replication, transcription of housekeeping genes, and assembly of the macromolecular machinery (de Jong et al. 2017; Zeng et al. 2021). The second is an adaptive component associated with the physiological adjustments required to overcome environmental constraints and re-establish cellular homeostasis (McMeekin et al. 2002).

Both adaptation and subsequent growth are strongly influenced by environmental variables, hereafter referred to as biokinetic conditions (Le Marc et al. 2002). Among the most relevant are temperature, pH, water activity, and salinity. Temperature regulates membrane fluidity, biochemical reaction kinetics, and cold- and heat-shock responses (Ratkowsky et al. 1991; Van Derlinden and Van Impe 2012). Variations in pH affect transmembrane proton gradients and the energetic requirements of intracellular homeostasis (Rosso et al. 1995; Akkermans et al. 2017), whereas reduced water activity and increased salinity induce osmotic stress and promote the synthesis or uptake of compatible solutes (McMeekin et al. 2002).

To describe microbial growth under these conditions, we consider the previously introduced non-autonomous first-order ordinary differential equation

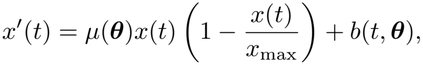

where *x*(*t*) denotes the microbial population, *x*_max_ is the carrying capacity, *µ*(***θ***) is the environment-dependent growth rate, and *b*(*t*, ***θ***) is a non-autonomous resource-flow contribution. For the present analysis, it is sufficient to assume *b*′(*t*) = *k*(***θ***)*B*(*t*), where *B*(*t*) is continuous and *k*(***θ***) denotes the environment-dependent resource exchange rate.

The growth rate depends on the vector of environmental conditions ***θ*** = (*θ*_1_, …, *θ*_*s*_) and can be expressed through secondary-model reduction functions as

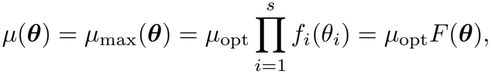

where *f*_*i*_(*θ*_*i*_) ∈ [0, 1] describes the effect of the *i*th environmental factor over its growth-permissive range (Zwietering et al. 1991; Rosso et al. 1995; Akkermans et al. 2017).

Analogously, the exchange rate is written as

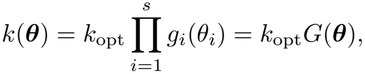

where *g*_*i*_(*θ*_*i*_) ∈ [0, 1] describes the corresponding environmental dependence of the exchange process. Coupling growth and exchange rates leads to the dimensionless celerity coefficient

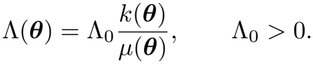

Rather than considering only the magnitude of these rates, the present study examines how their relative curvature varies across the biokinetic domain. The resulting framework is analyzed for several classical secondary growth models and subsequently assessed through numerical simulation and two experimental-data applications.

## 2 Notation and Analysis of the Celerity Coefficient

For notational convenience, we write *k*(*θ*_*p*_) = *k*_*p*_ and *µ*(*θ*_*p*_) = *µ*_*p*_, and denote by *N*_*ϵ*_(*θ*) = (*θ* − *ϵ, θ* + *ϵ*) the open *ϵ*-neighbourhood of *θ*. As usual, *f* ∈ *C*^*n*^(*J*) denotes a function that is *n* times continuously differentiable on the interval *J* . Moreover, we note *x* → *y* to abbreviate *x* tends to *y*.

We characterize the extrema of Λ through its partial derivative with respect to *θ*_*i*_,

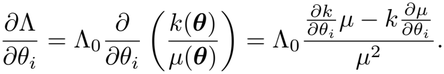

Since 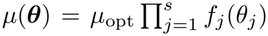, its partial derivative is 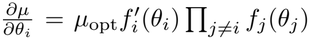. Hence, with respect to *θ*_*i*_, all factors *f*_*j*_ with *j* ≠ *i* remain constant. The multivariable problem can therefore be analyzed one environmental factor at a time whenever the secondary model is multiplicatively separable. The same argument applies to *G*(***θ***) and *k*(***θ***). Models containing explicit interactions between environmental factors require a genuinely multivariable treatment and are beyond the scope of the present study.

From this point onward, primes denote derivatives with respect to a single biokinetic variable, denoted by *θ*, while the remaining environmental variables are omitted for simplicity. We define Ω = (*θ*_min_, *θ* _max_) and denote its closure by 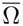 . Moreover, we assume *µ, k* > 0 in Ω. Hence, Λ′ = 0 if and only if *k*′*µ* − *kµ*′ = 0, which we refer to as the extreme condition for a point *θ*^*\**^. Using the extreme condition, the second derivative at *θ*^*\**^ is

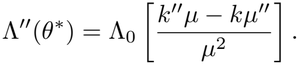

Since *µ* > 0 in Ω, if Λ′′(*θ*^*\**^) > 0, then *θ*^*\**^ corresponds to a local minimum of the celerity coefficient Λ. In this state, the relative concavity of the exchange rate is greater than that of the growth rate, representing a stable biokinetic regime in which the metabolic effort associated with adaptation is minimized. Conversely, if Λ ′′(*θ*^*\**^) *<* 0, then *θ*^*\**^ corresponds to a local maximum, characterizing a highly sensitive state in which the growth-acceleration demand of the population dominates the exchange capacity of the medium and maximizes celerity. If the balance condition *H*(*θ*) = 0 holds identically on an interval, then

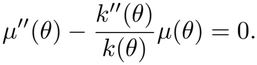

Since *k* is one solution of this linear differential equation, reduction of order gives

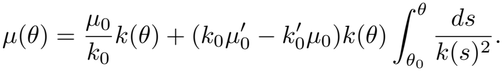

We refer to this family of solutions as the critical curve associated with *k*. Changes in environmental conditions modify both the resource flow and the growth rate relative to their optimal state *θ*_opt_. For example, a decrease in the environmental variable *θ*_*i*_ representing pH may reduce the corresponding cardinal reduction function *f*_*i*_, thereby decreasing the specific growth rate under suboptimal conditions (Rosso et al. 1995; Akkermans et al. 2017). We define the *µ*-critical and *k*-critical coefficients, also referred to as the growth and resource critical coefficients, respectively, as Λ_*µ*_(*θ*) = *µ*′′(*θ*)*/µ*(*θ*) and Λ_*k*_(*θ*) = *k*′′(*θ*)*/k*(*θ*). The functional forms of *k* and *µ* therefore determine the critical behaviour associated with the biokinetic variable *θ*. For 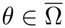, we define

- If Λ_*k*_ > Λ_*µ*_, the biokinetic state is sub-critical.
- If Λ_*k*_ *<* Λ_*µ*_, the biokinetic state is over-critical.
- If Λ_*k*_ = Λ_*µ*_, the biokinetic state is critical. If this equality holds throughout an interval, *µ* and *k* are related through the critical curve defined above.

For simplicity, we define *H*(*θ*) = Λ_*µ*_(*θ*) − Λ_*k*_(*θ*) as the critical curvature. Consequently, *H*(*θ*) > 0 corresponds to an over-critical state, *H*(*θ*) = 0 to a critical state, and *H*(*θ*) *<* 0 to a sub-critical state.

## 3 Main results

### Assumption 3.1

(Thermodynamic hypothesis) We assume that, in a neighbourhood of the optimal biokinetic condition, the normalized environmental transport capacity dominates the normalized growth response, that is, *G*(*θ*) ≥ *F* (*θ*) in *N*_*ϵ*_(*θ*_opt_). At *θ* = *θ*_opt_, we require *µ*(*θ*_opt_) = *µ*_opt_, *µ*′(*θ*_opt_) = 0, and *µ*′′(*θ*_opt_) *<* 0. Moreover, the resource exchange kinetics satisfy *k*(*θ*_opt_) = *k*_opt_, *k*′(*θ*_opt_) = 0, and *k*′′(*θ*_opt_) *<* 0. After rescaling to a common reference magnitude, we set *µ*_opt_ = *k*_opt_, so that *G*(*θ*) ≥ *F* (*θ*) is equivalent to *k*(*θ*) ≥ *µ*(*θ*) in *N*_*ϵ*_(*θ*_opt_).

Under these assumptions, we obtain the following result.

### Lemma 3.2

(Equilibrium condition) Let *µ, k* ∈ *C*^2^(Ω) and suppose that Assumption 3.1 holds. Then the following statements hold.

i. There exists *ϵ* > 0 such that *µ*(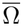) ≤ *k*(*θ*) for every *θ* ∈ *N*_*ϵ*_(*θ*_opt_). Moreover, *H*(*θ*_opt_) ≤ 0. If *k*′′(*θ*_opt_) ≠ *µ*′′(*θ*_opt_), then *H*(*θ*_opt_) *<* 0 and, *ϵ*′ ≤ *ϵ, H*(*θ*) *<* 0 for every 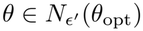. In particular, *θ*_opt_ and a neighbourhood of it are sub-critical.
ii. Assume that *k*′′(*θ*_opt_) ≠ *µ*′′(*θ*_opt_). If there exists *θ*_0_ ∈ Ω such that *H*(*θ*_0_) > 0, then there exists *θ*_*a*_ strictly between *θ*_0_ and *θ*_opt_ satisfying *H*(*θ*_*a*_) = 0. In particular,

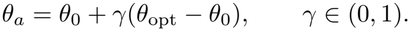

*Proof* Let *A*(*θ*) = *µ*(*θ*) − *k*(*θ*). Since *µ*, 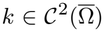, we have 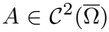. By Assumption 3.1, there exists *ϵ* > 0 such that *A*(*θ*) ≤ 0 for every *θ* ∈ *N*_*ϵ*_(*θ*_opt_) and, after the normalization *µ*_opt_ = *k*_opt_, *A*(*θ*_opt_) = 0. Hence, *θ*_opt_ is a local maximum of *A*, so that *A′* (*θ*_opt_) = 0 and *A*′′(*θ*_opt_) ≤ 0. Consequently, *µ*′′(*θ*_opt_) ≤ *k*′′(*θ*_opt_). Since *µ*(*θ*_opt_) = *k*(*θ*_opt_) = *µ*_opt_ > 0, it follows that

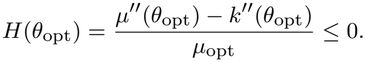

If *k*′′(*θ*_opt_) ≠ *µ*′′(*θ*_opt_), the previous inequality is strict and therefore *H*(*θ*_opt_) *<* 0. Since *H* is continuous in Ω, and let *ϵ*^*′*^ ≤ *ϵ* enough small, we obtain *H*(*θ*) *<* 0 for every 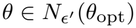. This proves statement (i).

For statement (ii), suppose that *H*(*θ*_0_) > 0. By statement (i), *H*(*θ*_opt_) *<* 0. Since Ω is an interval and *H* is continuous on the segment joining *θ*_0_ and *θ*_opt_, the Intermediate Value Theorem guarantees the existence of a point *θ*_*a*_ strictly between *θ*_0_ and *θ*_opt_ such that *H*(*θ*_*a*_) = 0. Every such point can be written as *θ*_*a*_ = *θ*_0_ + *γ*(*θ*_opt_ − *θ*_0_) for some *γ* ∈ (0, 1), which completes the proof.

Baranyi (Baranyi and Roberts 1994), based on the triphasic representation of microbial growth, proposed the relationship *t*_*λ*_ = *h*_0_*µ*^−1^. Here, *h*_0_ is a constant depending on the initial inoculum and environmental conditions. Geometrically, *h*_0_ represents the vertical distance between the initial inoculum (*y*_0_ in log CFU/g) and the *y*-intercept of the tangent to the exponential growth phase, expressed as *y*(*t*) = *y*_0_ + *µ*(*t* − *t*_*λ*_). Zwietering (Zwietering et al. 1991) examined this phenomenon under variable temperature conditions, while Adair et al. (Adair et al. 1989) described lag time through the empirical relationship log(*t*_*λ*_) = *p*(*T* − *q*)^−1^. In this expression, *T* denotes temperature, *p* is a fitting constant, and *q* represents the critical asymptotic temperature at which growth ceases, corresponding to *T*_min_ or, equivalently, to the upper limit *T*_max_. Several other approaches to microbial lag modeling have also been proposed (Swinnen et al. 2004; Vadasz and Vadasz 2005; Yates and Smotzer 2007).

Temperature-dependent lag time commonly exhibits hyperbolic behaviour. We seek to provide a more general mathematical framework for interpreting this phenomenon. To this end, we define the *inertial time* of a population as *t*_*I*_ = Ψ max*{*0, *H}*, or equivalently *t*_*I*_ = Ψ*H*_+_, where Ψ is a positive proportionality constant. We conjecture that the total lag time can be expressed as *t*_*λ*_ = *t*_*δ*_ + *t*_*I*_, where *t*_*δ*_ represents the basal biological latency, namely the minimum adaptation period required for the population to complete essential internal cellular processes.

Within the proposed framework, this definition provides a natural interpretation of population behaviour under optimal conditions. In a sub-critical regime, such as the optimal domain characterized by Lemma 3.2, the resource capacity sustains the growth demand (Λ_*k*_ ≥ Λ_*µ*_), which algebraically yields *t*_*I*_ = 0. Consequently, *t*_*λ*_ = *t*_*δ*_, which is expected to remain negligible or close to the minimum lag-time scale under optimal conditions (McMeekin et al. 2002). Conversely, environmental stress contributes to inertial time only when the system enters an over-critical state (Λ_*µ*_ > Λ_*k*_). In such regions, metabolic demand exceeds resource capacity, producing a positive inertial contribution (*t*_*I*_ > 0) that extends the lag phase beyond the basal latency *t*_*δ*_.

Recall that a function *f* is convex if and only if *f* (*y*) ≥ *f* (*x*) + *f*^*′*^(*x*)(*y* − *x*), with strict convexity corresponding to the strict form of this inequality. The following result characterizes the asymptotic behaviour of *H*, and consequently of *t*_*I*_, together with its main properties under this assumption.

### Theorem 1

*Let µ*, 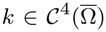, *and let* 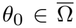 *satisfy µ*(*θ*_0_) = *µ*^*′*^(*θ*_0_) = 0 *and µ*′′(*θ*_0_) > 0. *Assume that* Λ_*k*_ *and* 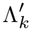 *are bounded in a one-sided neighbourhood of θ*_0_ *contained in* Ω. *Then the following statements hold*.

i. *As θ* → *θ*_0_, *H*(*θ*) = 2(*θ* − *θ*_0_)^−2^ + *O* (|*θ* − *θ*_0_|^−1^), *and therefore H*(*θ*) → +∞.
ii. *As θ* → *θ*_0_, *H*^*′*^(*θ*) = −4(*θ* − *θ*_0_)^−3^ + *O* ((*θ* − *θ*_0_)^−2^) . *Consequently, sufficiently close to θ*_0_, *H*^*′*^(*θ*) *<* 0 *for θ* > *θ*_0_, *whereas H*^*′*^(*θ*) > 0 *for θ < θ*_0_.
iii. *Let θ*_*c*_ ≠ *θ*_0_ *satisfy H*(*θ*_*c*_) = 0, *and suppose that H* > 0 *and H*′′ > 0 *throughout the open interval between θ*_0_ *and θ*_*c*_. *If θ*_0_ *< θ*_*c*_, *then H*^*′*^(*θ*) *<* 0 *throughout this interval. If θ*_*c*_ *< θ*_0_, *then H*^*′*^(*θ*) > 0 *throughout this interval*.

*Proof* By Taylor expansion around *θ*_0_,

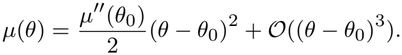

Hence, Λ_*µ*_(*θ*) = *µ*′′(*θ*)*µ*^−1^(*θ*) = 2(*θ* − *θ*_0_)^−2^ + *O* (|*θ* − *θ*_0_|^−1^). Since Λ_*k*_ is bounded, statement (i) follows.

Differentiating Λ_*µ*_ directly gives 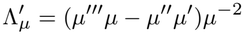. Using the Taylor expansions of *µ, µ*^*′*^ and *µ*^*′′′*^ around *θ*_0_ yields 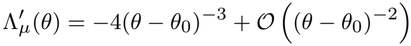. Since 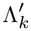 is bounded, statement (ii) follows.

Finally, assume first that *θ*_0_ *< θ*_*c*_. For any *θ* ∈ (*θ*_0_, *θ*_*c*_), strict convexity gives

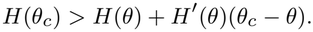

Since *H*(*θ*_*c*_) = 0, *H*(*θ*) > 0 and *θ*_*c*_ −*θ* > 0, it follows that *H*^*′*^(*θ*) *<* 0. The case *θ*_*c*_ *< θ*_0_ follows analogously.

### Lemma 3.3

Let *f* (*θ*) ∈ *C*^2^(*J*), and let *θ*_0_ ∈ *J*. If *f* (*θ*_0_) = *f*^*′*^(*θ*_0_) = 0 and *f*′′(*θ*_0_) > 0, then

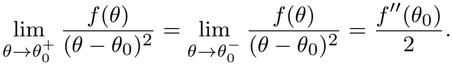

*Proof* Applying l’Hôpital’s rule twice gives

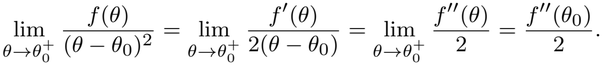

The left-hand limit follows analogously.

Consequently, *f*′′(*θ*)*f*^−1^(*θ*) ∼ 2(*θ*−*θ*_0_)^−2^, as *θ* → *θ*_0_, with the corresponding one-sided interpretation whenever *θ*_0_ is a boundary point.

### Remark 3.4

Cardinal boundaries need not possess the same local geometry. Whenever the secondary growth-rate function has a quadratic zero at a cardinal boundary and Λ_*k*_ remains regular there, Theorem 1 applies and *H*(*θ*) → +∞. Such a boundary is therefore asymptotically over-critical. By contrast, secondary models possessing a simple cardinal zero exhibit a different relative-curvature singularity. As shown below, simple zeros generically generate a first-order divergence of Λ_*µ*_, rather than the second-order divergence associated with quadratic zeros.

Predictive microbiology has long recognized that microbial physiological responses to environmental variables are not uniform throughout the biokinetic permissive range (McMeekin et al. 2002; Swinnen et al. 2004). This non-uniformity motivated the concept of a “normal physiological range”, or “comfort zone,” representing a stable metabolic interval within which environmental variations do not induce a substantial adaptation lag (Swinnen et al. 2004; Van Derlinden and Van Impe 2012). Outside this optimal domain, as conditions approach the cardinal limits *θ*_min_ or *θ*_max_, cells experience increasing biokinetic stress and reallocate cellular resources towards homeostatic and stress-response mechanisms, thereby modifying specific growth-rate kinetics and prolonging adaptation (Le Marc et al. 2002; Van Derlinden and Van Impe 2012; de Jong et al. 2017). Although these distinct behaviours have been represented empirically through piecewise secondary models such as the adapted Cardinal Temperature

Model with Inflection (Le Marc et al. 2002; Van Derlinden and Van Impe 2012), a general mathematical representation of these physiological regimes within a unified state-space domain remains lacking. We therefore partition 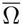 into three regions: Ω_min_ = [*θ*_min_, *θ*_1_), representing the minimum domain; Ω_opt_ = [*θ*_1_, *θ*_2_], representing the optimal domain or comfort zone; and Ω_max_ = (*θ*_2_, *θ*_max_], representing the maximum domain. Thus, 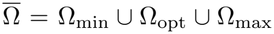. If a secondary model omits one or more of these regimes, the domain can be restricted accordingly to the subdomains represented by that model.

The logarithmic curvature index of a function *f* ∈ *C*^2^(*J*), defined on an interval *J* and satisfying *f*^*′*^ ≠ 0, is given by *I*(*f* ) = *f*′′*f* (*f*^*′*^)^−2^. We now establish several results concerning this curvature index within the proposed biokinetic framework.

### Theorem 2

*Let µ, k* ∈ *C*^4^(Ω) *and let J* ⊂ Ω *be an interval such that H* > 0, *H*′′ ≥ 0, 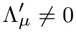, *and H*^*′*^ ≠ 0. *If* 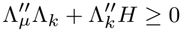 *and* 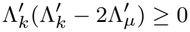 *for every θ* ∈ *J, then* 0 ≤ *I*(*H*) ≤ *I*(Λ_*µ*_).

*Proof* Let *J* ⊆ Ω be an interval on which the assumptions hold. We first establish the lower bound. By the definition of *I*(*f* ), together with *H*′′ ≥ 0 and *H* > 0, it follows that *I*(*H*) = *H*′′*H*(*H*^*′*^)^−2^ ≥ 0.

For the upper bound, using *H*′′ ≥ 0 and *H* > 0 and expanding 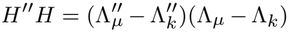, we obtain the identity 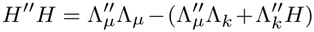. Since 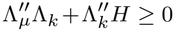 by hypothesis, it follows that 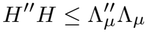. Hence, 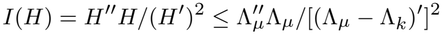.

Finally, since 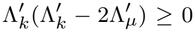 in *J*, expansion of the denominator yields *I*(*H*) ≤ *I*(Λ_*µ*_). This completes the proof.

### Corollary 3.5

Let *µ, k* ∈ *C*^4^(*J*), where *J* ⊂ Ω is an interval. The following statements hold.

i. If Λ_*k*_ and 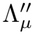 have the same sign, 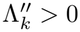, and *H* > 0, then 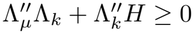.
ii. If 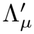 and 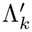 have different signs, then 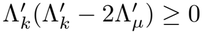.

Consequently, if the remaining hypotheses of Theorem 2 are also satisfied, Theorem 2 applies.

This corollary provides a more convenient set of sufficient conditions for applying Theorem 2 in the following analyses.

### Theorem 3

*Let µ* ∈ *C*^4^(*J*), *where* 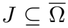 *is an interval, and assume that* Λ_*µ*_ > 0, 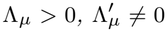, *and* 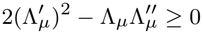 *for every θ* ∈ *J. Then, I*(Λ_*µ*_) ≤ 2.

*Proof* First, observe that if *f* ∈ *C*^2^(*J*), where *J* ⊂ Ω is an interval such that *f*^*′*^ ≠ 0 and *f* ≠ 0, then *I*(1*/f* ) + *I*(*f* ) = 2. Indeed,

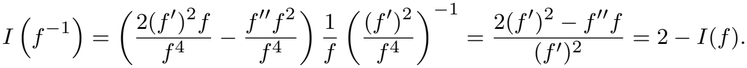

Since Λ_*µ*_ satisfies these conditions, 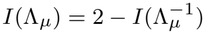. Moreover,

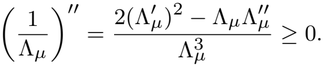

Since 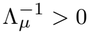, it follows that *I*(1*/*Λ_*µ*_) ≥ 0, and therefore *I*(Λ_*µ*_) ≤ 2.

An immediate consequence of convexity is that, if 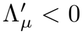 and 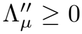 on an interval [*θ*_0_, *θ*_1_] ⊂ Ω, then, for every *θ* ∈ [*θ*_0_, *θ*_1_],

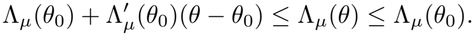

If, in addition, 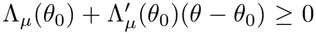, then 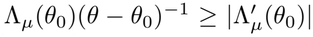. This motivates the study of the power law *P* (*n, θ*) = *a*(*θ* − *θ*_0_)^*n*^, where *a* > 0 and *n* ∈ ℝ. When *n* = −1, this formulation is conceptually equivalent to the empirical hyperbolic model traditionally used by Adair et al. (Adair et al. 1989) to describe the temperature dependence of lag time and subsequently considered within broader biokinetic temperature frameworks by Zwietering et al. (Zwietering et al. 1991).

### Theorem 4

*Let P* (*n, θ*) = *a*(*θ* − *θ*_0_)^*n*^, *where a* > 0 *and the function is considered on an interval where it is well defined. If n* ≠ 0, *then*

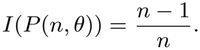

*Moreover, if n* ≠ 1, *then* Λ_*P* (*n,θ*)_ = *n*(*n* − 1)(*θ* − *θ*_0_)^−2^ *and, I*(Λ_*P* (*n,θ*)_) = 3*/*2. *For n* = 1, Λ_*P* (1,*θ*)_ ≡ 0, *and therefore I*(Λ_*P* (1,*θ*)_) *is not defined*.

*Proof* The first and second derivatives are *P*^*′*^(*n, θ*) = *an*(*θ* − *θ*_0_)^*n*−1^, and *P* ′′(*n, θ*) = *an*(*n* − 1)(*θ* − *θ*_0_)^*n*−2^ (respectively). For *n* ≠ 0, direct substitution gives *I*(*P* (*n, θ*)) = *P*′′*P*(*P*′)^−2^ = (*n* − 1)*n*^−1^. If *n* ∉ {0, 1}, then

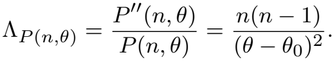

Therefore, 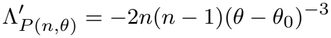, 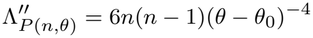, and hence

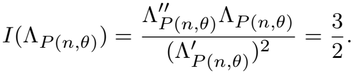

Finally, if *n* = 1, then *P* ′′(1, *θ*) = 0, so Λ_*P* (1,*θ*)_ ≡ 0 and its logarithmic curvature index is not defined.

### Proposition 5

(Cardinal-zero multiplicity) *Let f* (*θ*) = (*θ* − *θ*_0_)^*m*^*q*(*θ*), *where m* ∈ ℕ, *q* ∈ *C*^4^ *in a neighbourhood of θ*_0_, *and q*(*θ*_0_) ≠ 0. *Then*

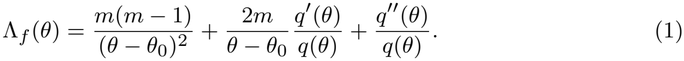

*The following asymptotic behaviours hold*.

i. *If m* ≥ 2, *then* Λ_*f*_ (*θ*) ∼ *m*(*m* − 1)(*θ* − *θ*_0_)^−2^ *and I*(Λ_*f*_ ) → 3*/*2.
ii. *If m* = 1 *and q*^*′*^(*θ*_0_) ≠ 0, *then* Λ_*f*_ (*θ*) ∼ 2*q*^*′*^(*θ*_0_)*q*(*θ*_0_)^−1^(*θ* − *θ*_0_)^−1^ *and I*(Λ_*f*_ ) → 2.

*Proof* Differentiating *f* (*θ*) = (*θ* − *θ* _0_)^*m*^*q*(*θ*) twice and dividing by *f* gives Eq. (1). If *m* ≥ 2, the second-order term dominates as *θ* → *θ*_0_, whereas for *m* = 1 this term vanishes and, provided *q*^*′*^(*θ*_0_) ≠ 0, the first-order term dominates. The corresponding limits of *I*(Λ_*f*_ ) follow by direct differentiation of the leading asymptotic terms.

## 4 Analysis of Secondary Models

The choice of the most appropriate secondary model depends on both the available data and the intended application. Different model structures generate distinct curvature patterns, endpoint behaviours, and critical properties. We consider polynomial, Bělehrádek or power-law, Ratkowsky and related, Arrhenius-type, Cardinal Model (CM), and adapted cardinal formulations. These model families are widely used in predictive microbiology to describe growth as a function of environmental conditions such as temperature, water activity, and pH, and provide a representative set of analytical examples for examining the proposed quantities Λ_*µ*_, Λ_*k*_, and *H*.

For each model, the growth-rate function *µ*(*θ*) is considered together with the corresponding resource or reference function *k*(*θ*), for which power-law formulations are used predominantly. This allows both relative curvatures to be examined within the same framework. Whenever possible, explicit analytical expressions are derived and their behaviour at critical points and limiting values of *θ* is characterized. Particular attention is given to the sign and magnitude of *H*, the logarithmic curvature index *I*(Λ_*µ*_), and the resulting inertial contribution *t*_*I*_ = Ψ*H*_+_.

### 4.1 Polynomial models

A polynomial model has the general form

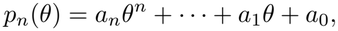

where *a*_*i*_ ∈ ℝ, *i* = 0, …, *n*, and *a*_*n*_ ≠ 0. Polynomial relationships have been widely used as empirical secondary models in predictive microbiology, particularly when flexibility in representing environmental responses is required. Their parameters do not necessarily have a direct biological interpretation, and inappropriate polynomial orders may produce unrealistic behaviour or overfitting (Geeraerd et al. 1998). Unlike the polynomial itself, whose behaviour depends directly on all its coefficients, 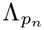 provides a normalized measure of curvature that allows polynomial models to be examined within the same framework as the other secondary models considered here. In particular, the behaviour of 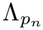 near a zero of *p*_*n*_ depends on its multiplicity. If *θ*_0_ is a zero of multiplicity *m*, so that *p*_*n*_(*θ*) = (*θ* −*θ*_0_)^*m*^ *p*_*n*−*m*_(*θ*) with *p*_*n*−*m*_(*θ*_0_) ≠ 0, then, as *θ* → *θ*_0_,

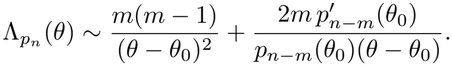

Thus, for a simple zero (*m* = 1), the leading quadratic term vanishes and the relative curvature generally exhibits a first-order singularity, whereas for a zero of multiplicity *m* ≥ 2, 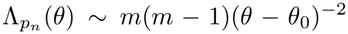. The quadratic divergence associated with *m* = 2 is of particular biological interest because it reproduces the asymptotic relative-curvature behaviour near the minimum temperature threshold *θ*_min_ in classical square-root models (Ratkowsky et al. 1991; Ross 1993) and cardinal parameter models (Rosso et al. 1993, 1995). Therefore, Proposition 5 shows that a polynomial zero of multiplicity *m* ≥ 2 satisfies 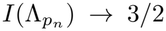, as *θ* → *θ*_0_. For a simple zero, provided that the corresponding regular factor satisfies 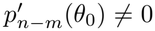, one instead obtains 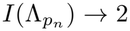 as *θ* → *θ*_0_.

#### Remark 4.1

(Cubic spline representation) Let *s* ∈ *C*^2^ be a positive cubic spline representing 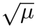, so that *µ* = *s*^2^. On every open interval between consecutive knots,

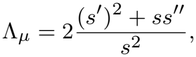

and, wherever *s*^*′*^ ≠ 0, *I*(*µ*) = (1 + *I*(*s*))*/*2. Since *s, s*^*′*^, and *s*′′ are continuous across spline knots, *µ*, Λ_*µ*_, and *I*(*µ*) are also continuous there whenever the corresponding denominators do not vanish. Within each cubic interval, where *s*^*′′′′*^ = 0, direct differentiation gives

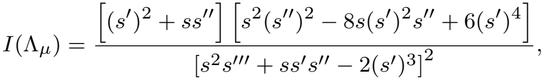

provided 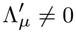. Because a cubic spline is generally not *C*^3^ at its knots, *s*^*′′′*^ may be discontinuous and consequently *I*(Λ_*µ*_) is naturally interpreted piecewise, with one-sided values at the knots. Finally, if *s* vanishes at a boundary with finite multiplicity, then *µ* = *s*^2^ has an even-order zero. Proposition 5 therefore yields *I*(Λ_*µ*_) → 3*/*2. Thus, spline representations of 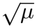 naturally preserve the quadratic-zero curvature class at vanishing boundaries, although they do not reproduce the simple-zero asymptotic class unless a different representation of *µ* is adopted.

### 4.2 Bělehrádek model or power law

The restricted Bělehrádek model is defined as

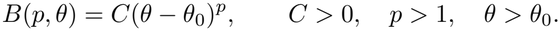

This function belongs to the power-law family *P* (*n, θ*) with *b* = 0 and *n* > 1. Its analytical properties are therefore covered by the general results established above. Modeling the resource exchange rate is less straightforward in the general setting. Since population–medium exchange is assumed to occur in an open system and the resource flow *b*(*t*) represents the thermodynamic window of adaptation, a structured form of *k*(*θ*) is required to avoid incompatible assumptions. Accordingly, in the following analyses the environmental resource exchange rate *k*(*θ*) is represented by a Bělehrádek-type power law with general exponent *n*.

### 4.3 Ratkowsky model and variants

The square-root model developed by Ratkowsky et al. is structurally a particular case of the temperature–rate relationship originally introduced by Bělehrádek in 1926 (Ross 1993; McMeekin et al. 2002). This connection received limited attention in the early predictive microbiology literature until Ross (Ross 1993) revisited Bělehrádek’s work and identified the square-root model as a parsimonious quadratic case (*p* = 2 ) of the broader power-law family (Ross 1993; McMeekin et al. 2002).

Ratkowsky et al. (Ratkowsky et al. 1991) proposed that “the square root of the specific growth rate is linear with temperature” under suboptimal conditions (Zwietering et al. 1991). This relationship can be written as

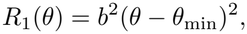

where *θ* denotes temperature in the original formulation. Thus, *R*_1_ is a particular power law with *n* = 2 and *θ*_0_ = *θ*_min_. By Theorem 4, 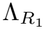 (*θ*) = 2(*θ* − *θ*_min_)^−2^ and 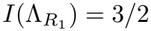. We refer to this restricted formulation as *R*_1_.

For its asymptotic behaviour, *H*(*θ*) = 2(*θ* − *θ*_min_)^−2^ − *n*(*n* − 1)*θ*^−2^. Since Λ_*k*_ remains bounded at *θ*_min_ > 0, Theorem 1 gives 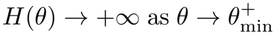. Moreover, *H*^*′*^ (*θ*) *<* 0 sufficiently close to *θ*_min_. If 1 *< n* ≤ 2, then *n*(*n* − 1) ≤ 2 and, since *θ* − *θ*_min_ *< θ* for *θ* > *θ*_min_ > 0, it follows that *H*^*′*^(*θ*) *<* 0 throughout the admissible domain. For *n* > 2, however, global monotonicity is not guaranteed and *H*^*′*^ eventually changes sign. This provides a mathematical interpretation of the commonly observed asymptotic lag-time behaviour *t*_*λ*_ ∼ *h*_0_*µ*^−1^, and particularly of its logarithmic representation (Baranyi and Roberts 1994; Swinnen et al. 2004), with the divergence associated with the cardinal limit *θ*_min_.

Ratkowsky et al. (Ratkowsky et al. 1983) subsequently proposed the complete Ratkowsky model by introducing the upper cardinal limit *θ*_max_, corresponding to temperature in the original formulation

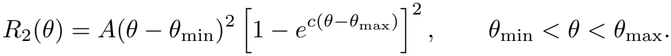

For convenience, let *d* = *θ* − *θ*_min_ and 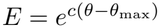. The relative curvature is then

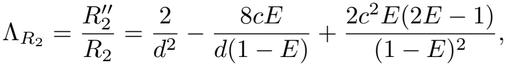

and the critical curvature becomes

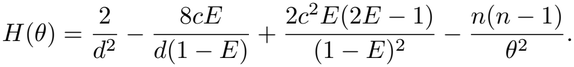

At the lower cardinal-temperature boundary, as 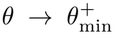, the relative curvature behaves asymptotically as 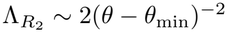.

At the upper cardinal-temperature boundary, setting *ε* = *θ*_max_ − *θ* gives

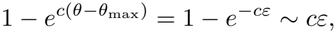

and therefore *R*_2_(*θ*) 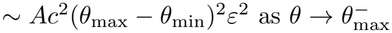. Hence, the upper boundary is also quadratic. Both cardinal boundaries of *R*_2_ therefore correspond to quadratic zeros and produce positive divergent relative curvature near the limits of the growth-permissive domain. Whenever the conditions of Theorem 1(iii) are satisfied in Ω _min_ and Ω_max_, one obtains *H*^*′*^ *<* 0 and *H*^*′*^ > 0, respectively, characterizing the distinct convergence behaviour near *θ*_min_ and *θ*_max_. In terms of lag phase and the inertial time *t*_*I*_, these divergences are associated with the cessation of cellular division under extreme chilling and thermal inactivation conditions, respectively (Ratkowsky et al. 1983; Rosso et al. 1995). At both asymptotic limits, the logarithmic curvature index satisfies 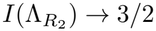. Finally, the global inequality 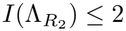 was numerically satisfied over the admissible parameter ranges considered here, consistently with Theorem 3. Finally, we consider the asymmetric Ratkowsky–Zwietering formulation (Zwietering et al. 1991) used in the experimental validation

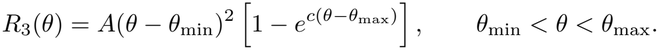

Its lower boundary remains a quadratic zero, whereas its upper boundary is simple. Consequently, 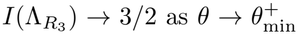, while 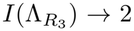 as 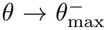. Thus, *R*_2_ and *R*_3_ share a similar cardinal structure but exhibit fundamentally different upper-boundary geometries.

### 4.4 Arrhenius temperature model

We next consider an Arrhenius-type temperature dependence, with *θ* denoting the environmental variable in the general formulation. Arrhenius relationships have historically provided a fundamental thermodynamic benchmark for describing the temperature dependence of microbial growth and lag parameters within a restricted normal physiological range (Adair et al. 1989; McMeekin et al. 2002)

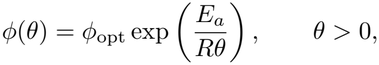

where *E*_*a*_ represents the activation energy of the rate-limiting biological reaction and *R* is the universal gas constant (Ratkowsky et al. 1991; McMeekin et al. 2002). Defining *A* = *E*_*a*_*/R* > 0, the relative curvature coefficient is Λ_*ϕ*_(*θ*) = *A*^2^*θ*^−4^ + 2*Aθ*^−3^, while the logarithmic curvature index can be obtained explicitly as *I*(Λ_*ϕ*_) = (2*θ* + *A*)(6*θ* + 5*A*)(3*θ*+2*A*)^−2^. Direct comparison with 2 gives 2−*I*(Λ_*ϕ*_) > 0. Consequently, *I*(Λ_*ϕ*_) *<* 2 for every *A, θ* > 0. More precisely, direct calculation gives *I*(Λ_*ϕ*_) ∈ [5*/*4, 4*/*3], so the upper bound of Theorem 3 holds globally for the Arrhenius model.

The second derivative of the critical curvature is *H*′′(*θ*) = 20*A*^2^*θ*^−6^ +24*Aθ*^−5^ − 6*n*(*n*− 1)*θ*^−4^. Hence, *H*′′(*θ*) ≥ 0 is equivalent to 10*A*^2^ + 12*Aθ* − 3*n*(*n* − 1)*θ*^2^ ≥ 0. Therefore, convexity of *H* is not automatic but can be assessed explicitly from the model parameters and the temperature interval. This condition is particularly relevant near the boundaries of the permissive range, where thermal inactivation and macromolecular denaturation increasingly influence microbial kinetics (Adair et al. 1989; McMeekin et al. 2002), and provides one of the conditions required for the convexity-based analysis of *H*.

### 4.5 Cardinal model

The Cardinal Temperature Model (CTM), proposed by Rosso et al. (Rosso et al. 1993, 1995), is defined as

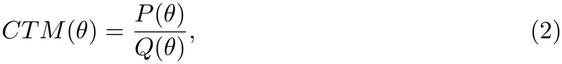

where

- *P* (*θ*) = (*θ* − *θ*_max_)(*θ* − *θ*_min_)^2^.
- *Q*(*θ*) = (*θ*_opt_ − *θ*_min_)[(*θ*_opt_ − *θ*_min_)(*θ* − *θ*_opt_) − (*θ*_opt_ − *θ*_max_)(*θ*_opt_ + *θ*_min_ − 2*θ*)].

Since *Q*(*θ*) is linear in *θ* and therefore *Q*′′(*θ*) = 0, simplification gives

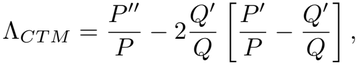

where

- *P*^*′*^(*θ*) = (*θ* − *θ*_min_)^2^ + 2(*θ* − *θ*_max_)(*θ* − *θ*_min_).
- *P* ′′(*θ*) = 4(*θ* − *θ*_min_) + 2(*θ* − *θ*_max_).
- *Q*^*′*^(*θ*) = (*θ*_opt_ − *θ*_min_)[(*θ*_opt_ − *θ*_min_) + 2(*θ*_opt_ − *θ*_max_)].

The corresponding critical curvature is *H*(*θ*) = Λ_*CTM*_ (*θ*) − *n*(*n* − 1)*θ*^−2^. At the lower cardinal boundary, the model has second-order contact with the horizontal axis, so *CTM* has a quadratic zero at *θ*_min_. Accordingly, 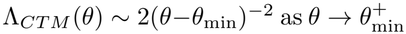, and therefore *I*(Λ_*CTM*_ ) → 3*/*2. In contrast, the upper cardinal boundary corresponds to first-order contact, or a simple zero, with *CTM* (*θ*) ∼ *C*_+_(*θ*_max_ − *θ*) as 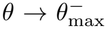. Thus, the relative curvature exhibits a negative first-order divergence, Λ_*CTM*_ (*θ*) → −∞ with |Λ_*CTM*_ (*θ*)| = *O* ((*θ*_max_ − *θ*)^−1^), and consequently *I*(Λ_*CTM*_ ) → 2.

The cardinal model therefore exhibits two distinct asymptotic curvature regimes: a quadratic-zero regime at the lower cardinal limit, associated with a gradual cold-limiting transition, and a simple-zero regime at the upper cardinal limit, associated with the steep decline in growth near thermal inactivation conditions (Rosso et al. 1993, 1995). However, the inequality *I*(Λ_*CTM*_ ) ≤ 2 cannot be assumed to hold universally throughout the entire cardinal domain and must be assessed within the admissible interior interval.

### 4.6 Asymmetric cardinal temperature model

The asymmetric cardinal model (aCTMI), also referred to in the literature as the adapted Cardinal Temperature Model with Inflection (aCTMI), introduces an additional transition temperature *θ*_*c*_ and permits distinct functional behaviour on either side of the optimal condition *θ*_opt_ (Le Marc et al. 2002; Van Derlinden and Van Impe 2012). Its piecewise formulation is

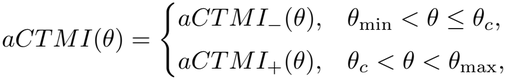

where the superoptimal and near-optimal branch is given by

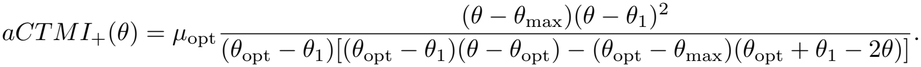

To ensure mathematical continuity at the transition boundary *θ* = *θ*_*c*_, the suboptimal branch satisfies the matching condition *aCTMI*_−_(*θ*) = *aCTMI*_+_(*θ*_*c*_)(*θ* − *θ*_min_)^2^(*θ*_*c*_ − *θ*_min_)^−2^ (Le Marc et al. 2002; Akkermans et al. 2017). On the lower-*θ* branch, the model can be written as *µ*_−_(*θ*) = *C*(*θ* − *θ*_min_)^2^, where *C* > 0 collects the remaining constant model parameters. Consequently, the celerity analysis of this suboptimal branch is structurally identical to that of the restricted Ratkowsky model (*R*_1_) near its lower boundary.

On the upper-*θ* branch, the rate function can be written as *µ*_+_(*θ*) = *C*_+_(*θ* − *θ*_max_)(*θ* − *θ*_1_)^2^*D*^−1^(*θ*), where *D*(*θ*) = (*θ*_opt_ − *θ*_1_)[(*θ*_opt_ − *θ*_1_)(*θ* − *θ*_opt_) − (*θ*_opt_ − *θ*_max_)(*θ*_opt_+*θ*_1_ − 2*θ*)]. Since *D*(*θ*) is linear in *θ*, and therefore *D*′′(*θ*) = 0, the logarithmic derivative 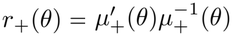 is

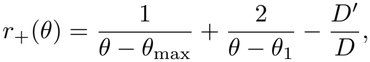

where *D*^*′*^ = (*θ*_opt_ − *θ*_1_)[(*θ*_opt_ − *θ*_1_) + 2(*θ*_opt_ − *θ*_max_)] is constant. Applying 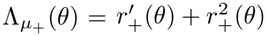 and expanding gives the explicit relative-curvature expression

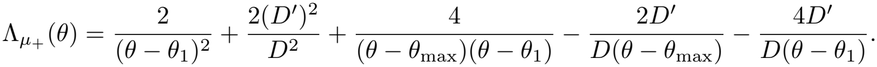

An important structural feature follows from this formulation. As 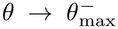, the growth rate behaves asymptotically as a simple zero, *µ*_+_(*θ*) ∼ *C*_+_(*θ*_max_ − *θ*) (Rosso et al. 1993; Akkermans et al. 2017). This produces a first-order singularity in relative curvature, satisfying 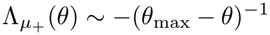 through its second-derivative contribution. Consequently, the logarithmic curvature index satisfies 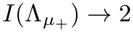 at the upper survival boundary. This behaviour represents a major structural difference from the complete Ratkowsky model (*R*_2_), which exhibits quadratic decay at both cardinal limits.

The main analytical and asymptotic curvature properties of the secondary models considered in this section are summarized in Table 1.

**Table 1:** Summary of the curvature properties of the considered secondary growth models. The critical curvature *H* is evaluated using the power-law exchange function *k*(*T* ) = *AT*^*n*^, *n* > 1.

| **Model** | *I*(Λ<sub>*μ*</sub>) ≤ 2 | Λ<sub>*μ*</sub> → +∞ | *I*(Λ<sub>*μ*</sub>) asymptotic |
|---|---|---|---|
| Bělehrádek | Yes | Yes | 3/2 |
| Restricted Ratkowsky (*R*<sub>1</sub>) | Yes | Yes | 3/2 |
| Complete Ratkowsky (*R*<sub>2</sub>) | Numerically verified | Yes, both ends | 3/2 at both ends |
| Ratkowsky–Zwietering (*R*<sub>3</sub>) | Numerically verified | Lower end only | 3/2 cold; 2 hot |
| Arrhenius | Yes | *T* → 0<sup>+</sup> | [5/4, 4/3] |
| CTM | **Not universal** | Lower end only | 3/2 cold; 2 hot |
| aCTMI | Cold branch: Yes | Lower end only | 3/2 cold; 2 hot |

## 5 Discussion

Two complementary validation analyses were used to assess the proposed framework. Validation A evaluated the ability of the curvature-based formulation to describe lag-time variation using the Zwietering dataset (Zwietering et al. 1994), comparing three independently fitted secondary growth models and two alternative representations of Λ_*k*_. Validation B examined the relationship between curvature balance and a separately estimated thermal-regime transition in *L. monocytogenes* CIP 7831 (Bajard et al. 1996).

Model performance was assessed using the mean squared error, 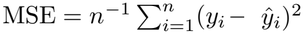, its square root 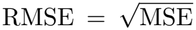, and the coefficient of determination, 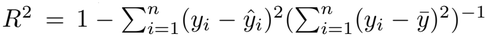. Metrics were calculated on the response scale specified for each analysis.

Smooth secondary-model parameters were estimated by non-linear least squares using the *Trust Region Reflective* algorithm implemented in SciPy (Virtanen et al. 2020). The aCTMI and constrained *C*^2^ spline fits were obtained by constrained optimization using *SLSQP*. Parameter standard errors reported for the Validation A growth models were derived from the asymptotic covariance matrix of the corresponding least-squares fits. Data processing and visualization were performed using NumPy (Harris et al. 2020), pandas (McKinney 2010), and Matplotlib (Hunter 2007).

### Biophysical Interpretation of Cardinal Boundary Divergences

The mathematical analysis of Λ_*µ*_ across classical secondary growth models reveals a structural distinction between the lower and upper permissive boundaries. At the lower temperature limit *θ*_min_, both the complete Ratkowsky model (*R*_2_) (Ratkowsky et al. 1983) and CTM (Rosso et al. 1993, 1995) exhibit second-order contact with the horizontal axis. Within the present framework, this quadratic zero produces the asymptotic behavior described by Proposition 5, and therefore *I*(Λ_*µ*_) → 3*/*2. This geometry corresponds to a progressive increase in relative curvature as growth approaches the lower permissive boundary. Conversely, the CTM (Rosso et al. 1993, 1995) and adapted cardinal formulations such as that of Le Marc et al. (2002) exhibit a simple zero at the upper cardinal boundary. A simple upper zero generically produces a first-order singularity, Λ_*µ*_ ∼ *C*(*θ*_max_ − *θ*)^−1^, *C* ≠ 0, for which *I*(Λ_*µ*_) → 2 as 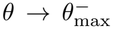. The main analytical and asymptotic properties of the models considered are summarized in Table 1.

Physiologically, this mathematical asymmetry is consistent with the different constraints acting near the two thermal boundaries. Suboptimal chilling progressively restricts metabolic activity, whereas temperatures approaching the upper permissive limit are associated with increasingly severe cellular damage and loss of growth capacity (Ratkowsky et al. 1983; Rosso et al. 1995). The distinction between quadratic and simple zeros therefore provides a geometric representation of this asymmetric boundary behavior without assigning the corresponding singularity to a unique molecular mechanism.

### Compatibility with Classical and Stochastic Growth Theories

The proposed framework is compatible with several physiological concepts that have traditionally been modeled separately. In predictive microbiology, lag time *t*_*λ*_ and maximum specific growth rate *µ*_max_ are commonly related through the physiological-state parameter *h*_0_ = *t*_*λ*_*µ*_max_, which is approximately constant when the initial physiological state of the inoculum is fixed (Baranyi and Roberts 1994; Swinnen et al. 2004). The present formulation provides a complementary geometric interpretation of this empirical “work to be done” concept: changes in lag response depend not only on the magnitude of *µ*, but also on its relative curvature Λ_*µ*_ and, more generally, on the imbalance *H*.

The framework is also compatible with stochastic interpretations of microbial adaptation. According to Baranyi (1998), population lag can emerge from a distribution of individual-cell adaptation states, with the asymptotic representation *t*_*λ*_ → − log(*α*)*µ*^−1^ as *N* → ∞, where *α* denotes the mean physiological suitability of the initial inoculum (Baranyi 1998; Swinnen et al. 2004). The curvature-based formulation does not replace this stochastic interpretation but provides a deterministic population-level description in which the environmental dependence of adaptive delay is encoded through the geometry of the secondary growth response. In this sense, *H*_+_ can be interpreted as a macroscopic measure of the additional adaptive imbalance induced by the environmental condition.

Although R3, CTM, and R2 provided broadly comparable descriptions of the growth-rate data (Fig. 1a), their different second-order geometries produced markedly different lag-time responses (Fig. 1b). The CTM-based formulations provided the lowest errors, with only a marginal improvement when the power-law contribution Λ_*k*_ = *n*(*n*−1)*T*^−2^ was introduced (RMSE 0.3693 for CTM_0_ and 0.3673 for CTM_*n*_–where subscripts 0 and n denote Λ_*k*_ = 0 or the inclusion of the power-law term, respectively). The simpler CTM_0_ formulation was therefore retained as the parsimonious (i.e., a low-complexity formulation with few parameters) representation (Ross 1993). In contrast, inclusion of Λ_*k*_ substantially improved the R3 formulation, reducing RMSE from 0.4896 to 0.3963 and increasing *R*^2^ from 0.8606 to 0.9086. For R2, the fitted exponent approached *n* = 1, corresponding to Λ_*k*_ → 0, and no improvement over R2_0_ was obtained.

**Fig. 1:**
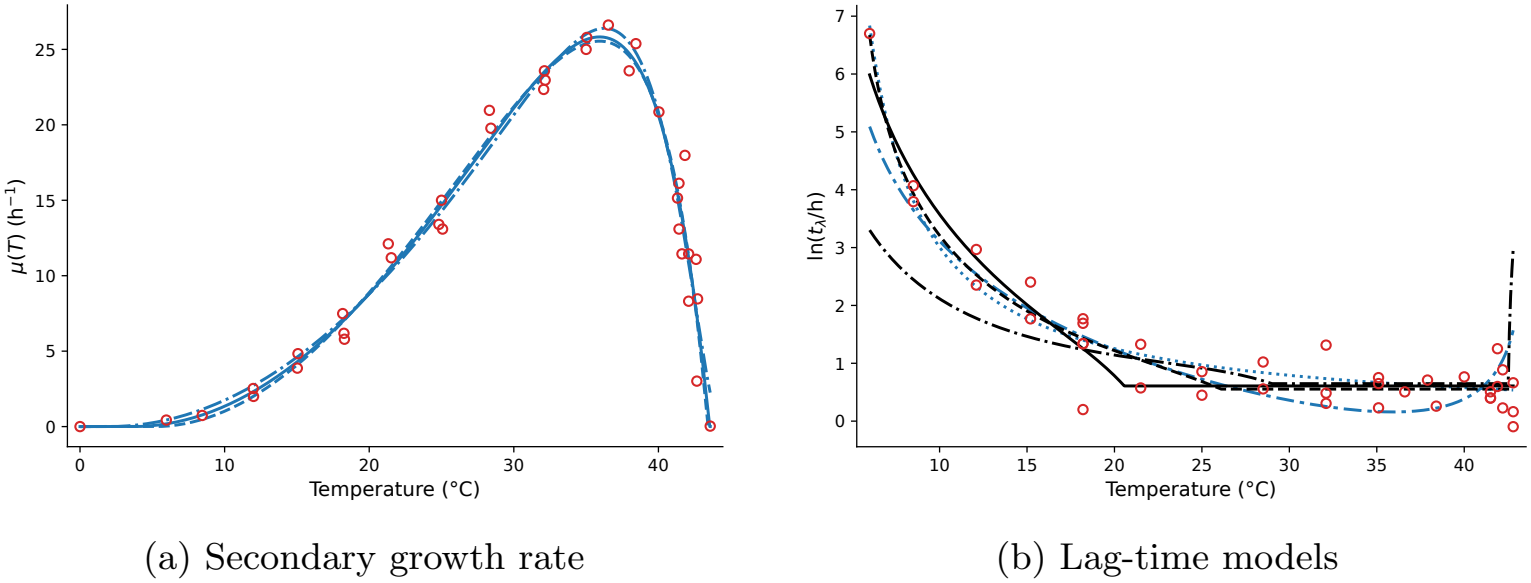
Validation A model fits and comparisons using the Zwietering dataset (Zwietering et al. 1994). (a) Secondary growth models fitted to the observed *µ*(*T* ) data. Red open circles represent experimental observations; blue solid, dashed, and dash-dotted lines correspond to R3, CTM, and R2, respectively. (b) Lag-time models fitted to the observed ln(*t*_*λ*_*/*h) data. Red open circles represent experimental observations; black solid, dashed, and dash-dotted lines correspond to R3_*n*_, CTM_0_, and R2_0_, respectively, while blue dotted and long dash-dotted lines represent the Adair–Zwietering and reciprocal models.

**Fig. 2:**
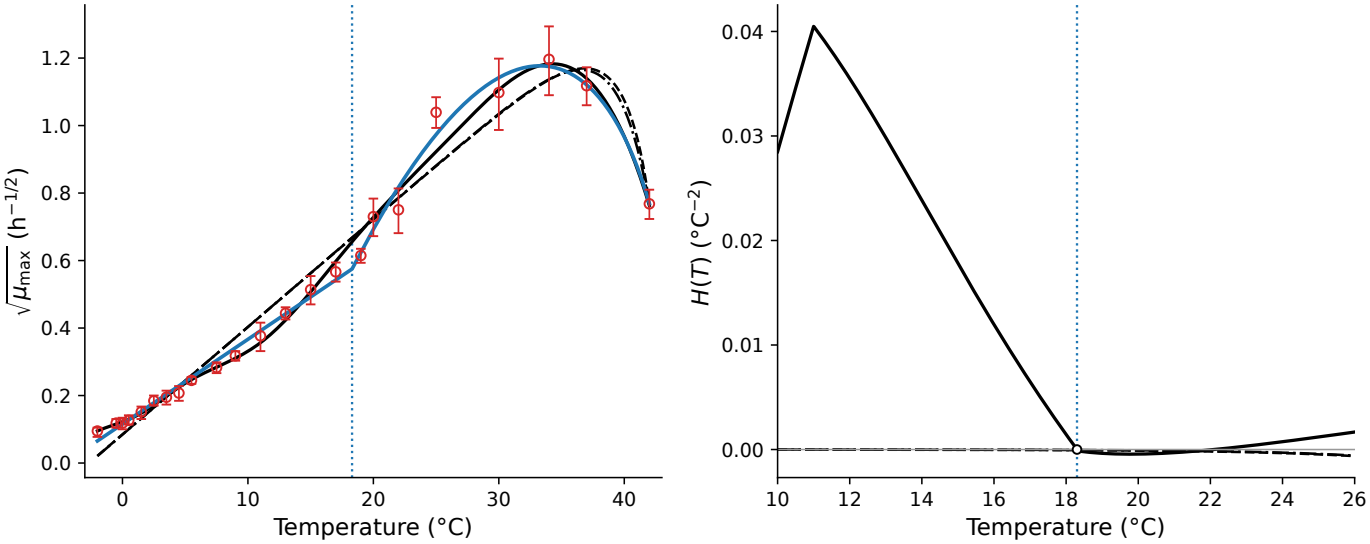
Validation B for *L. monocytogenes* CIP 7831. (a) Observed 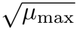 values and fitted aCTMI (blue solid), constrained *C*^2^ spline (black solid), R3 (black dashed), and R2 (black dash-dotted) responses. (b) Corresponding curvature imbalance *H*(*T* ) for the smooth representations using the quadratic resource law. The blue dotted line indicates the independently estimated aCTMI transition temperature *T*_*c*_ = 18.3018°C.

These results indicate that the contribution of Λ_*k*_ is dependent on the geometry of the underlying secondary growth model rather than being uniformly negligible or necessary. The comparatively poor performance of R2 is consistent with its quadratic upper cardinal zero, which generates a stronger relative-curvature divergence near the upper boundary, whereas R3 and CTM possess simple upper zeros. Notably, the parsimonious CTM_0_ formulation performed comparably to the Adair–Zwietering model, while R3_*n*_ approached the same level of agreement despite its distinct curvature-based construction (Table 2).

**Table 2:**
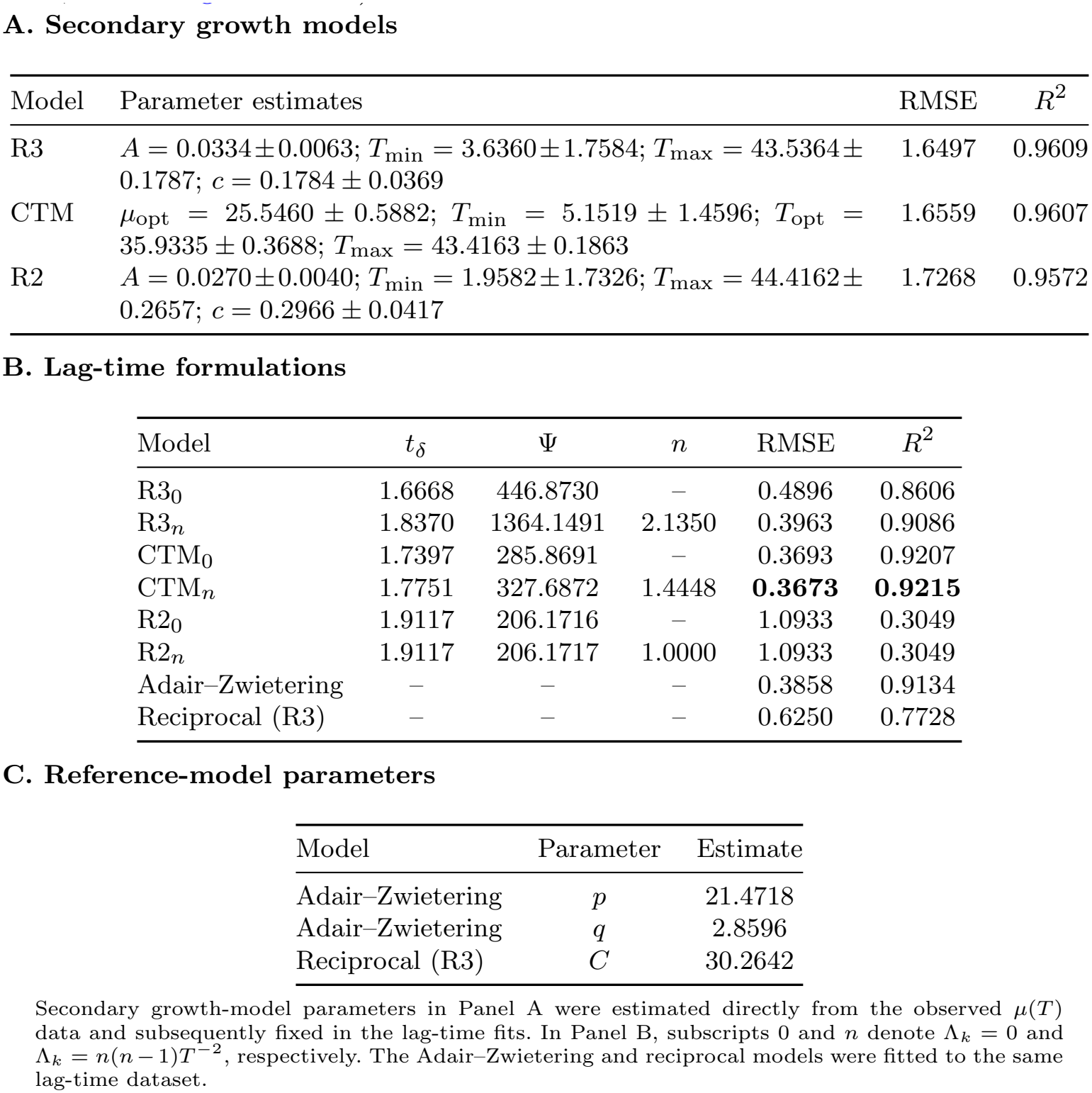
Parameter estimates and goodness-of-fit statistics for the secondary growth models, curvature-based lag-time formulations, and reference lag models (Adair et al. 1989; Zwietering et al. 1994).

| **A. Secondary growth models** |  |  |  |  |  |
| Model | Parameter estimates | RMSE | *R*<sup>2</sup> |  |  |
|---|---|---|---|---|---|
| R3 | *A* = 0.0334 ± 0.0063; *T*<sub>min</sub> = 3.6360 ± 1.7584; *T*<sub>max</sub> = 43.5364 ± 0.1787; *c* = 0.1784 ± 0.0369 | 1.6497 | 0.9609 |  |  |
| CTM | *μ*<sub>opt</sub> = 25.5460 ± 0.5882; *T*<sub>min</sub> = 5.1519 ± 1.4596; *T*<sub>opt</sub> = 35.9335 ± 0.3688; *T*<sub>max</sub> = 43.4163 ± 0.1863 | 1.6559 | 0.9607 |  |  |
| R2 | *A* = 0.0270 ± 0.0040; *T*<sub>min</sub> = 1.9582 ± 1.7326; *T*<sub>max</sub> = 44.4162 ± 0.2657; *c* = 0.2966 ± 0.0417 | 1.7268 | 0.9572 |  |  |
| **B. Lag-time formulations** |  |  |  |  |  |
| Model | *t*<sub>*δ*</sub> | Ψ | *n* | RMSE | *R*<sup>2</sup> |
| R3<sub>0</sub> | 1.6668 | 446.8730 | – | 0.4896 | 0.8606 |
| R3<sub>*n*</sub> | 1.8370 | 1364.1491 | 2.1350 | 0.3963 | 0.9086 |
| CTM<sub>0</sub> | 1.7397 | 285.8691 | – | 0.3693 | 0.9207 |
| CTM<sub>*n*</sub> | 1.7751 | 327.6872 | 1.4448 | **0.3673** | **0.9215** |
| R2<sub>0</sub> | 1.9117 | 206.1716 | – | 1.0933 | 0.3049 |
| R2<sub>*n*</sub> | 1.9117 | 206.1717 | 1.0000 | 1.0933 | 0.3049 |
| Adair–Zwietering | – | – | – | 0.3858 | 0.9134 |
| Reciprocal (R3) | – | – | – | 0.6250 | 0.7728 |
| **C. Reference-model parameters** |  |  |  |  |  |
| Model | Parameter | Estimate |  |  |  |
| Adair–Zwietering | *p* | 21.4718 |  |  |  |
| Adair–Zwietering | *q* | 2.8596 |  |  |  |
| Reciprocal (R3) | *C* | 30.2642 |  |  |  |

Secondary growth-model parameters in Panel A were estimated directly from the observed *μ*(*T*) data and subsequently fixed in the lag-time fits. In Panel B, subscripts 0 and *n* denote Λ<sub>*k*</sub> = 0 and Λ<sub>*k*</sub> = *n*(*n* − 1)*T*<sup>−2</sup>, respectively. The Adair–Zwietering and reciprocal models were fitted to the same lag-time dataset.

**Table 3:**
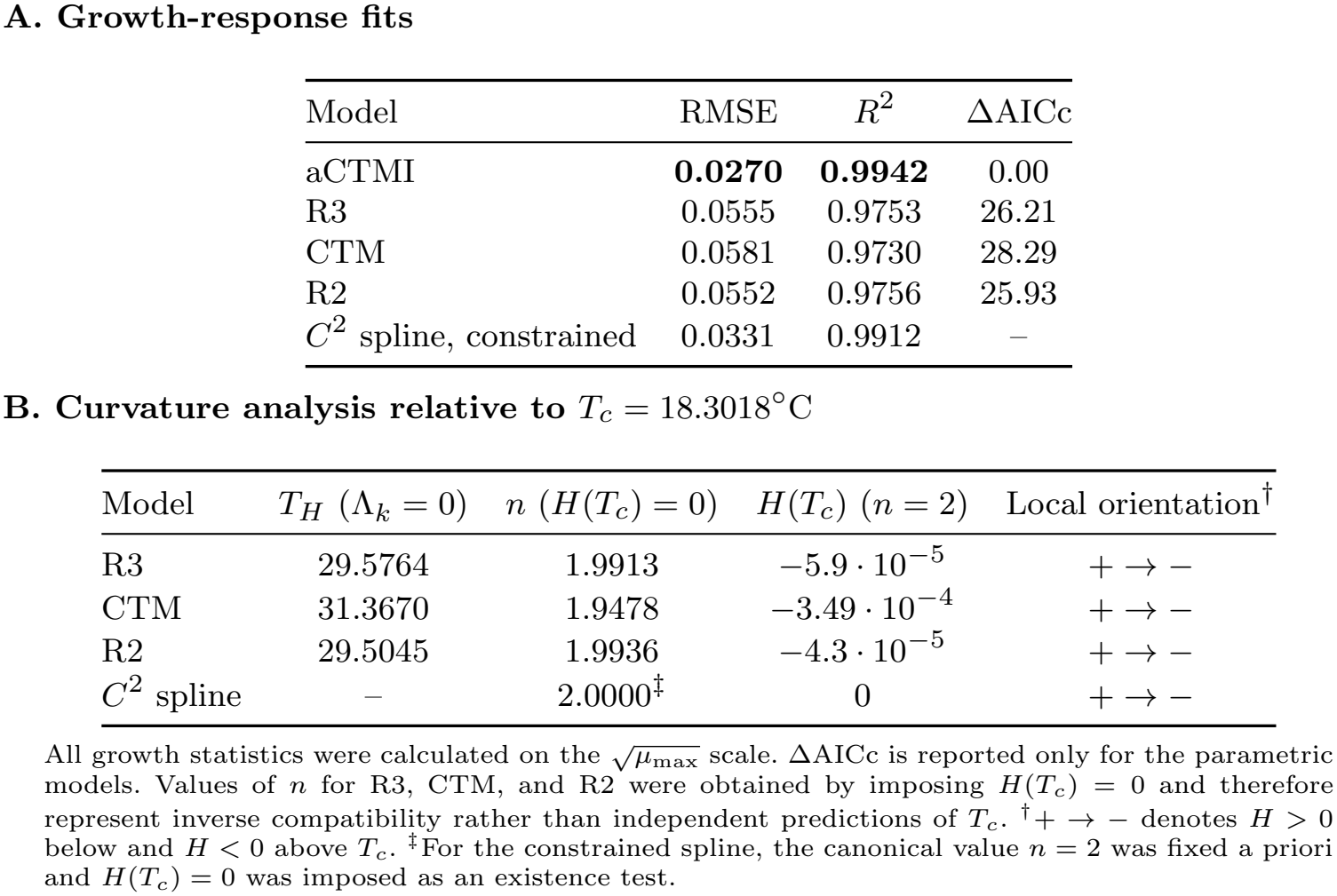
Validation B results for the thermal transition of *Listeria monocytogenes* CIP 7831.

| **A. Growth-response fits** |  |  |  |  |
| Model | RMSE | *R*<sup>2</sup> | ΔAICc |  |
|---|---|---|---|---|
| aCTMI | **0.0270** | **0.9942** | 0.00 |  |
| R3 | 0.0555 | 0.9753 | 26.21 |  |
| CTM | 0.0581 | 0.9730 | 28.29 |  |
| R2 | 0.0552 | 0.9756 | 25.93 |  |
| *C*<sup>2</sup> spline, constrained | 0.0331 | 0.9912 | – |  |
| **B. Curvature analysis relative to** *T*<sub>*c*</sub> = 18.3018°C |  |  |  |  |
| Model | *T*<sub>*H*</sub> (Λ<sub>*k*</sub> = 0) | *n* (*H*(*T*<sub>*c*</sub>) = 0) | *H*(*T*<sub>*c*</sub>) (*n* = 2) | Local orientation<sup>†</sup> |
| R3 | 29.5764 | 1.9913 | −5.9 · 10<sup>−5</sup> | + → − |
| CTM | 31.3670 | 1.9478 | −3.49 · 10<sup>−4</sup> | + → − |
| R2 | 29.5045 | 1.9936 | −4.3 · 10<sup>−5</sup> | + → − |
| *C*<sup>2</sup> spline | – | 2.0000<sup>‡</sup> | 0 | + → − |

All growth statistics were calculated on the √*μ*<sub>max</sub> scale. ΔAICc is reported only for the parametric models. Values of *n* for R3, CTM, and R2 were obtained by imposing *H*(*T*<sub>*c*</sub>) = 0 and therefore represent inverse compatibility rather than independent predictions of *T*<sub>*c*</sub>. <sup>†</sup>+ → − denotes *H* > 0 below and *H* < 0 above *T*<sub>*c*</sub>. <sup>‡</sup>For the constrained spline, the canonical value *n* = 2 was fixed a priori and *H*(*T*<sub>*c*</sub>) = 0 was imposed as an existence test.

### Structural Transition and Curvature Balance

The aCTMI provided strong statistical evidence for a transition in the anomalous suboptimal response of *L. monocytogenes* CIP 7831, yielding *T*_*c*_ = 18.3018°C with RMSE = 0.0270 and *R*^2^ = 0.9942. Its advantage over R3, CTM, and R2 remained substantial after penalizing model complexity (ΔAICc > 25), indicating that the transition cannot be attributed solely to the additional flexibility of the piecewise formulation. However, the conventional smooth models did not reproduce this transition directly through *H* = 0 with Λ_*k*_ = 0, their suboptimal zeros occurred between 29.5 and 31.4°C. When the analysis was inverted by imposing *H*(*T*_*c*_) = 0, R3, CTM, and R2 yielded *n* = 1.9913, 1.9478, and 1.9936, respectively. Despite their different global geometries, all three values were close to the canonical quadratic case *n* = 2. The corresponding solutions showed *H* > 0 below *T*_*c*_ and *H <* 0 above it, so that the curvature-dependent inertial contribution *H*_+_ vanishes across the transition. Nevertheless, this inverse calculation establishes compatibility rather than prediction: fixing *n* = 2 a priori brought the classical models close to balance at *T*_*c*_ but did not produce an exact sign-changing zero.

## 6 Conclusion

The proposed framework describes microbial adaptation through the relative-curvature imbalance *H*, with *H*_+_ determining the curvature-dependent contribution to lag time and *H* = 0 defining local balance between growth and resource-exchange geometries. Analytical results further show that quadratic and simple cardinal zeros generate distinct asymptotic curvature regimes, with *I*(Λ_*µ*_) → 3*/*2 and *I*(Λ_*µ*_) → 2, respectively.

Validation A showed that the contribution of Λ_*k*_ is model-dependent: it substantially improved R3, was negligible for CTM, and provided no improvement for R2. Validation B showed that the piecewise aCTMI transition at *T*_*c*_ = 18.302°C is not automatically reproduced by conventional smooth models. However, imposing *H*(*T*_*c*_) = 0 yielded resource exponents remarkably close to the canonical quadratic value (*n* ≈ 2) across R3, CTM, and R2. Notably, a global *C*^2^-smooth representation with *n* = 2 retained a high-quality fit (RMSE = 0.0331) nearly comparable to the piecewise aCTMI while faithfully reproducing the expected sign transition of *H*. This finding suggests that *H*(*T*_*c*_) = 0 serves as a plausible, approximate critical-state criterion, leaving open the door for fully continuous, second-order thermodynamic formulations in dynamic environments.

These results support relative curvature as a common geometric descriptor of adaptive delay and thermal-regime transitions, while showing that the critical state depends on the joint representation of *µ* and *k*. Further work should focus on independent characterization of resource exchange and on extending the framework to interacting environmental variables.

## References

Adair C, Kilsby DC, Whittall PT (1989) Comparison of the schoolfield (non-linear arrhenius) model and the square root model for predicting bacterial growth in foods. Food Microbiology 6(1):7–18

Akkermans S, Noriega Fernandez E, Logist F, et al (2017) Introducing a novel interaction model structure for the combined effect of temperature and ph on the microbial growth rate. International Journal of Food Microbiology 240:85–96

Bajard S, Rosso L, Fardel G, et al (1996) The particular behaviour of Listeria monocytogenes under sub-optimal conditions. International Journal of Food Microbiology 29(2-3):201–211

Baranyi J (1998) Comparison of stochastic and deterministic concepts of bacterial lag. Journal of Theoretical Biology 192(3):403–408

Baranyi J, Roberts TA (1994) A dynamic approach to predicting bacterial growth in food. International Journal of Food Microbiology 23(3-4):277–294

Geeraerd AH, Herremans CH, Cenens C, et al (1998) Application of artificial neural networks as a secondary model in predictive microbiology. Journal of Food Safety 18(3):169–185. 10.1111/j.1745-4565.1998.tb00213.x

Harris CR, Millman KJ, van der Walt SJ, et al (2020) Array programming with NumPy. Nature 585:357–362. 10.1038/s41586-020-2649-2

Hunter JD (2007) Matplotlib: A 2D graphics environment. Computing in Science & Engineering 9(3):90–95. 10.1109/MCSE.2007.55

de Jong H, Casagranda S, Giordano N, et al (2017) Mathematical modelling of microbes: metabolism, gene expression and growth. Journal of The Royal Society Interface 14(137):20170502

Le Marc Y, Huchet V, Bourgeois CM, et al (2002) Modelling the growth kinetics of listeria as a function of temperature, ph and organic acid concentration. International Journal of Food Microbiology 73(2-3):219–237

McKinney W (2010) Data Structures for Statistical Computing in Python. In: Proceedings of the 9th Python in Science Conference, pp 56–61, [DOI]: 10.25080/Majora-92bf1922-00a

McMeekin TA, Olley J, Ratkowsky DA, et al (2002) Predictive microbiology: towards the interface and beyond. International Journal of Food Microbiology 73(2-3):395–407

Ratkowsky DA, Lowry RK, McMeekin TA, et al (1983) Model for bacterial culture growth rate throughout the entire biokinetic temperature range. Journal of Bacteriology 154(3):1222–1226

Ratkowsky DA, Ross T, McMeekin TA, et al (1991) Comparison of arrhenius-type and bělehrádek-type models for prediction of bacterial growth in foods. Journal of Applied Bacteriology 71(5):452–459

Ross T (1993) Bělehrádek-type models. Journal of Industrial Microbiology 12(3-5):180–189

Rosso L, Lobry JR, Flandrois JP (1993) An unexpected correlation between cardinal temperatures of microbial growth highlighted by a new model. Journal of Theoretical Biology 162(4):447–463

Rosso L, Lobry JR, Bajard S, et al (1995) Convenient model to describe the combined effects of temperature and ph on microbial growth. Applied and Environmental Microbiology 61(2):610–616

Swinnen IAM, Bernaerts K, Dens EJJ, et al (2004) Predictive modelling of the microbial lag phase: a review. International Journal of Food Microbiology 94(2):137–159

Vadasz P, Vadasz AS (2005) Predictive modeling of microorganisms: Lag and lip in monotonic growth. International Journal of Food Microbiology 102(3):257–275

Van Derlinden E, Van Impe JF (2012) Modeling growth rates as a function of temperature: Model performance evaluation with focus on the suboptimal temperature range. International Journal of Food Microbiology 158(1):73–78

Virtanen P, Gommers R, Oliphant TE, et al (2020) SciPy 1.0: Fundamental Algorithms for Scientific Computing in Python. Nature Methods 17:261–272. 10.1038/s41592-019-0686-2

Yates GT, Smotzer T (2007) On the lag phase and initial decline of microbial growth curves. Journal of Theoretical Biology 244(3):511–517

Zeng H, Rohani R, Huang WE, et al (2021) Understanding and mathematical modelling of cellular resource allocation in microorganisms: a comparative synthesis. BMC Bioinformatics 22(1):467

Zwietering MH, de Koos JT, Hasenack BE, et al (1991) Modeling of bacterial growth as a function of temperature. Applied and Environmental Microbiology 57(4):1094–1101

Zwietering MH, Cuppers HGAM, de Wit JC, et al (1994) Evaluation of data transformations and validation of a model for the effect of temperature on bacterial growth. Applied and Environmental Microbiology 60(1):195–203

